# Single-chain variable fragment anchoring with C_H_4 IgM for mammalian display

**DOI:** 10.64898/2026.12.18.774599

**Authors:** Charlotte Chaloner, Erin R. Spearing, John S. Tregoning, Edward J. Carr

## Abstract

Single-chain variable fragments (scFv) are composed of immunoglobulin heavy and light chain variable regions connected by a flexible linker peptide and have been utilised in phage-, yeast- and mammalian-based antibody display assays. For mammalian display, scFv have been expressed on the cell surface via synthetic constructs such as a c-myc tag with the PDGF receptor transmembrane domain. Here, we describe a mammalian display system where an scFv is tethered to the cell surface using the transmembrane domain and cytoplasmic tail of IgM via the C_H_4 domain of IgM, termed C_H_4-scFv. After transient transfection of HEK293T cells of a single plasmid, our C_H_4-scFv were successfully detected on the cell surface via flow cytometry using antibodies to either the linker peptide or the C_H_4 domain of IgM. To demonstrate antigen-scFv binding and specificity we displayed an scFv version of RB1, the precursor to the respiratory syncytial virus (RSV) prophylactic monoclonal clesrovimab and the fusion (F) glycoprotein from RSV as bait. Using fluorescently labelled antigen baits, we demonstrated that our C_H_4-scFv specifically binds to cognate antigen, but not to an irrelevant antigen. Additionally, we mutated key antigen-binding residues within the complementarity determining regions of the heavy chain to disrupt binding. These mutations prevented the C_H_4-scFv from binding the antigen as measured by flow cytometry. The simplicity of our C_H_4-scFv construct allows for straightforward heavy and light antibody region editing, facilitating *in vitro* library creation, antibody maturation by mutagenesis, and lab-in-the-loop AI-directed antibody discovery.

**Highlights:**

- The CH4 domain of IgM can be used to tether single-chain variable fragments (scFv) to the cell surface of mammalian cells and binds target antigen.
- A single plasmid is sufficient for expression, allowing easy exchange of VH and VL or mutations for antibody screening.
- Mutating key binding residues within the complementarity determining regions (CDR) of the single-chain variable fragment disrupts binding to target antigen but it remains expressed on the surface and can be detected by flow cytometry.
- CH4-specific detection reagents can be used to identify surface expression by flow cytometry, allowing display and screening of linker sequences.

## Introduction

Single-chain variable fragment (scFv) display is a proven antibody discovery technique. Performed *in vitro*, scFv display is not subject to immune tolerance and therefore particularly suited to discovering antibodies against antigens normally cloaked from the humoral immune system *in vivo*. Targets of display-discovered monoclonals include cytokines; for example, the precursor of adalimumab (Mab32) that neutralises TNF was discovered with phage (1,2). Other human targets include ubiquitin, and post-translational modifications (3). Display approaches exist using ribosomes, phage, yeast and mammalian cells. All approaches physically tether function (scFv antigen binding) to information (the corresponding scFv DNA sequence) (4). During display experiments, binding and non-binding scFv are physically separated, by immunoprecipitation (ribosome and phage) or by cell sorting (yeast and mammalian cells). Fluorescence activated cell sorting (FACS) has the advantage of more complex gating including calibration for surface density of scFv and screening different antigens in parallel (5). Differences between host cells (bacteria, yeast, mammalian) and gene delivery methods confer per-approach performance characteristics, such as feasible library sizes. Mammalian display allows for post-translational modifications, mitigating against development failure when changing from ribosome, phage or yeast into mammalian expression lines used for pre-clinical and GMP monoclonal production. Traditionally, mammalian display was restricted by small library sizes, but the proliferation of massively parallel oligonucleotide synthesis approaches, high-density suspension cell lines, and ever-cheapening single cell sequencing techniques to readout hits reduces the impact of this limitation. A forwards-looking platform would therefore combine mammalian cells, present scFv in a context reminiscent of antibody, use FACS, and have potential to scale.

Full-length membrane-bound IgM display is an option for mammalian antibody display (6), and takes advantage of the signalling inert intracellular tail of IgM (KVK*). IgM display scales poorly as two plasmids need to be updated – one for each antibody’s heavy and light chain (and pairing to retain) or requires long synthesised nucleotide constructs (e.g. heavy-P2A-light). Either cloning strategy rapidly becomes labour-/cost-prohibitive. The first described mammalian scFv display used a fully synthetic scaffold of c-myc coupled to the transmembrane domain of the PDGF receptor (7,8), an irrelevant cell anchor for monoclonal discovery. Other scFv fusion proteins suggest alternative cell membrane anchors are possible: scFv have been joined with an immunoglobulin superfamily domain from the crystal fragment (Fc) portion of an antibody, usually from IgG’s Fc. Biomedicines combining scFv with the final domain of the IgG1 heavy chain (C_H_3) are undergoing evaluation in clinical trials for multiple applications. These include a fluorescent humanised anti-PSMA (prostate-specific membrane antigen) minibody for real-time cancer imaging during prostatectomy (9), or conjugated to a PET tracer (10,11); and the anti-CD8 minibody ^89^Zr-crefmirlimab berdoxam, which is in a phase 2 study for non-invasive imaging of T cell infiltration, aiming to predict immunotherapy response in solid cancers (NCT05013099).

Here, we describe a mammalian display system in which scFv is tethered to the final C-terminal domain of IgM (C_H_4) with the IgM transmembrane domain and cytoplasmic tail. This system allows transient scFv expression from a single plasmid, in which the antigen binding components are in close proximity (∼500bp). This adjacency simplifies scFv editing, updating and replacement. Surface delivery can be detected with anti-C_H_4 reagents, rather than the scFv linker. C_H_4-scFv is applicable to *in vitro* library creation, antibody maturation by mutagenesis, and for lab-in-the-loop AI-directed antibody discovery.

## Methods

### Plasmids

pcDNA3-J chain was a gift from Erik Procko (Addgene plasmid #145146; http://n2t.net/addgene:145146; RRID:Addgene_145146) (12).

### Preparation of plasmid backbones

Plasmids were linearised by PCR in a 50 µL reaction volume using Platinum Superfi II Master Mix (12368050), the PCR program is described in table 1. Relevant primer pairs are shown in table 2.

**Table 1.**
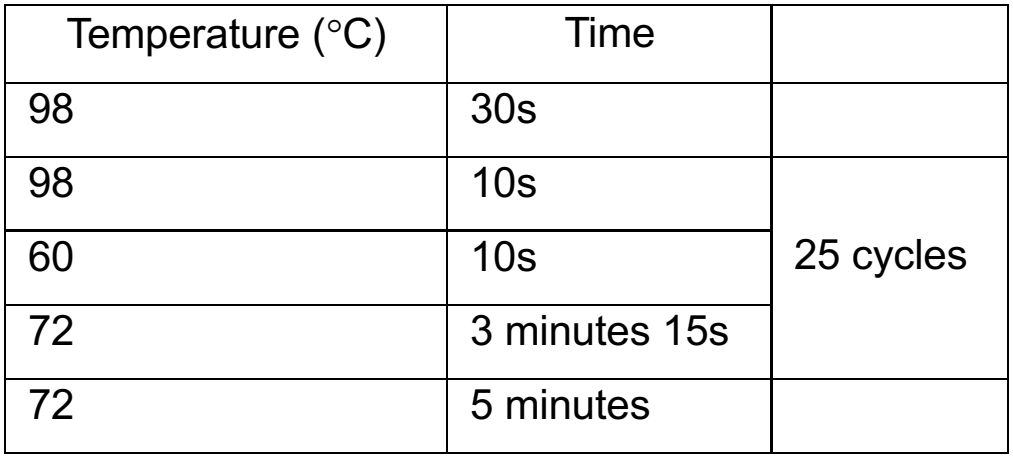
PCR amplification conditions.

**Table 2.**
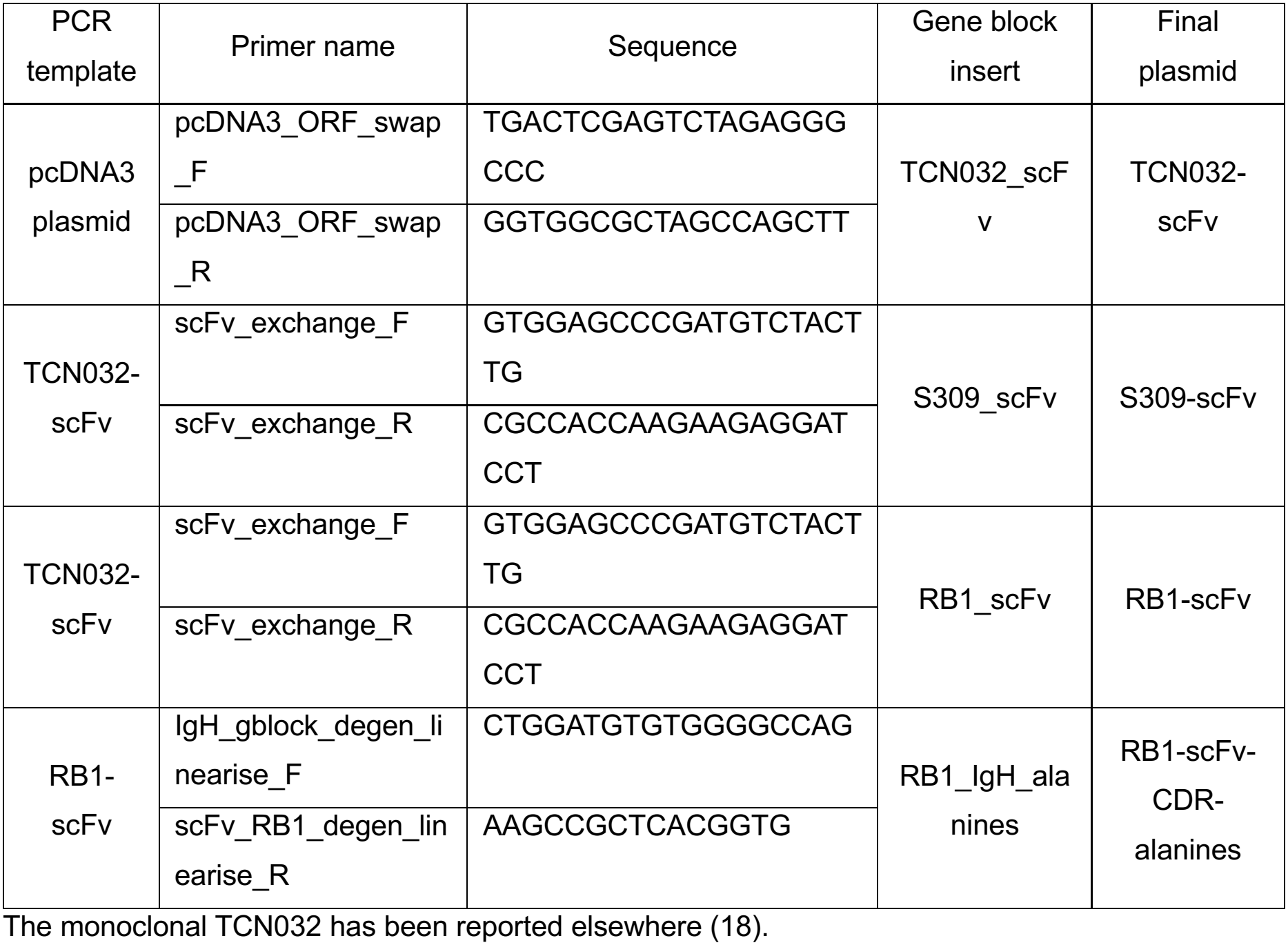
Plasmids, primers and gene blocks used in this study.

5 µL of the linearised plasmids were then DpnI treated in a 10 µL reaction volume (NEB, R0176L). The PCR products were incubated with DpnI at 37°C for 15 minutes, the enzyme was then inactivated for 20 minutes at 80°C and the reaction was stopped.

### Gene blocks

We retrieved the heavy and light chain amino acid sequences for RB1 from PDB crystal structures (9MML; (13)), and gene block design is further described in the results. S309 gene blocks were designed in the same way from published amino acid sequences (14). Gene blocks were synthesised by Integrated DNA technologies (IDT) and were resuspended in nuclease free water to a concentration of 10 ng/µL and stored at -20°C.

### HiFi assembly

Linearised plasmid backbones and gene block were assembled using NEB HiFi DNA Assembly Master Mix (E2621L) in a 20 µL reaction. The reactions were incubated in a thermocycler at 50°C for 60 minutes.

### In silico selection of RB1 mutants

To select heavy chain residues for alanine replacement, we visualised the RB1-RSV-F complex in PyMOL v 3.1.8 (PDB 6OUS) (15,16). A 3.5Å distance cutoff was applied to identify paratope residues. Interacting residues were validated using LigPlot+ v2.3.1 (17).

### Bacterial transformation, plasmid extraction & sequencing

HiFi reaction products were transformed into NEB 5-alpha competent *E. coli* (C2987H). Transformed bacteria were grown overnight on LB plates with ampicillin (100 µg/mL). Colonies on plates were picked and grown in LB broth overnight with 100 µg/mL carbenicillin (Merck, C1613-1ML). Plasmids were extracted from liquid cultures using the Qiagen QIAprep Spin Miniprep Kit (27106) as per manufacturer’s instructions. All plasmids were confirmed by direct sequencing (Full Circle).

### Cell culture & transfection

HEK293T cells were obtained in house from The Francis Crick Institute Cell Science STP (Science & Technology Platform). The cells were maintained at 37°C, 5% CO_2_ in DMEM 10% FBS (D10). The day prior to transfection, HEK293T cells were plated at a concentration of 10^5^ live cells/mL in 92 µL of D10 in a U-bottom 96-well plate. The next day, plasmid DNA (table 2) was diluted in 1:90 in optiMEM (31985062) and Mirus TransIT reagent (MIR 2700) was added to the diluted DNA at a ratio of 3:1 (TransIT:DNA) and incubated for 15 minutes at room temperature. 9 µL of the DNA-TransIT mixture was then added dropwise to each well. The cells were then incubated at 37°C, 5% CO_2_.

The hybridoma cell line, IF11, directed against C_H_4, was a generous gift by Patricia Mongini (19), Feinstein Institutes for Medical Research, via Pavel Tolar (now UCL) and Peter Rosenthal (Crick) (20). IF11 cells were maintained by the Cell Science STP. After culture of IF11 in IMEM 10% FBS at 37°C, 5% CO_2_, the supernatant was harvested by centrifugation at 1500 rpm for 5 minutes and stored at - 20°C until use. Before use, the supernatant was filtered with a 0.22 µM filter.

### Preparation of antigen baits

2.5 µL (1.5 µg) of biotinylated Respiratory syncytial virus A (RSV, strain A2) pre-F protein from AcroBiosystems (RSF-V82E7) was diluted in 115 µL of PBS in the presence of 1.5 µL protease inhibitor (Merck, Protease Inhibitor Cocktail Set I, 539131-10VL). On ice, 1.6 µL of streptavidin-BV421 (Biolegend, 405225) or -APC (Biolegend, 405207) was added 5 times every 15 minutes.

8 µL of biotinylated recombinant SARS-CoV-2 B.1.351 or B.1.1.7 Spike protein S1 (Biolegend, 798104 & 560304) was diluted in 107 µL of PBS. The Spike protein was multimerised with fluorescently labelled streptavidin, as described for pre-F.

### Flow cytometry

On day 3 post-transfection cells were harvested for flow cytometry analysis. To harvest the cells, the media was removed and the cells were washed with PBS (no Mg^++^ or Ca^++^) and incubated with 100 µL PBS-5mM EDTA for 5 minutes at 37°C. The EDTA was then quenched with 100 µL D10.

The cells were then incubated with FcR Blocking Reagent human (Miltenyi, 130-059-901) and Zombie-NIR (Biolegend, 423105) diluted 1/1000 in PBS for 15 minutes at room temperature. Cells were then stained with anti-Whitlow/218 Linker (Cell Signalling, 62405S, clone E3U7Q) at a final dilution of 1/100 in flow cytometry buffer (Invitrogen, 00-42222-26) and 5 µL of each antigen bait for 1 hour on ice. To stain for C_H_4, cells were first resuspended in 100 µL of neat IF11 cell supernatant with 5 µL of each antigen bait. The cells were then washed twice before a secondary anti-mouse IgG PE antibody (Biolegend, 406607) was added for 30 minutes. After staining, the cells were washed with flow cytometry buffer and finally resuspended in flow cytometry buffer ready for acquisition. The samples were acquired on a BD Fortessa. Analysis was performed using FlowJo.

## Results

### scFv-C_H_4 design and transient cell surface expression

To develop a C_H_4-based scFv expression system we selected RB1, an antibody specific for site IV of the respiratory syncytial virus (RSV) fusion glycoprotein (F) (15). RB1 was originally identified through screening human memory B cells, and is the parent antibody for MK-1654, now licensed for RSV prophylaxis as clesrovimab. For the scFv linker between heavy and light chains we used a Whitlow/218 linker (21), commonly used in CAR T cell therapies that has readily available detection reagents. Finally, we opted to adopt a “hingeless” linker of valine and glutamic acid between scFv and C_H_4 (Figure 1a) (22). We used the C_H_4 domain of IgM and its transmembrane and intracellular tail (KVK), since this does not signal in HEK293 cells (which lack Igα and Igβ) (23,24). A single gene block of the whole construct was used for HiFi-based insertion into pcDNA3. We first confirmed membrane expression 48 hours after transient infection in HEK293T cells by flow cytometry with a monoclonal antibody specific for the Whitlow linker (Figure 1b). Next, we designed a universal PCR to replace V_H_-linker-V_L_ with other scFv of interest (universal PCR primers Table 2; Figure 1c).

**Figure 1.**
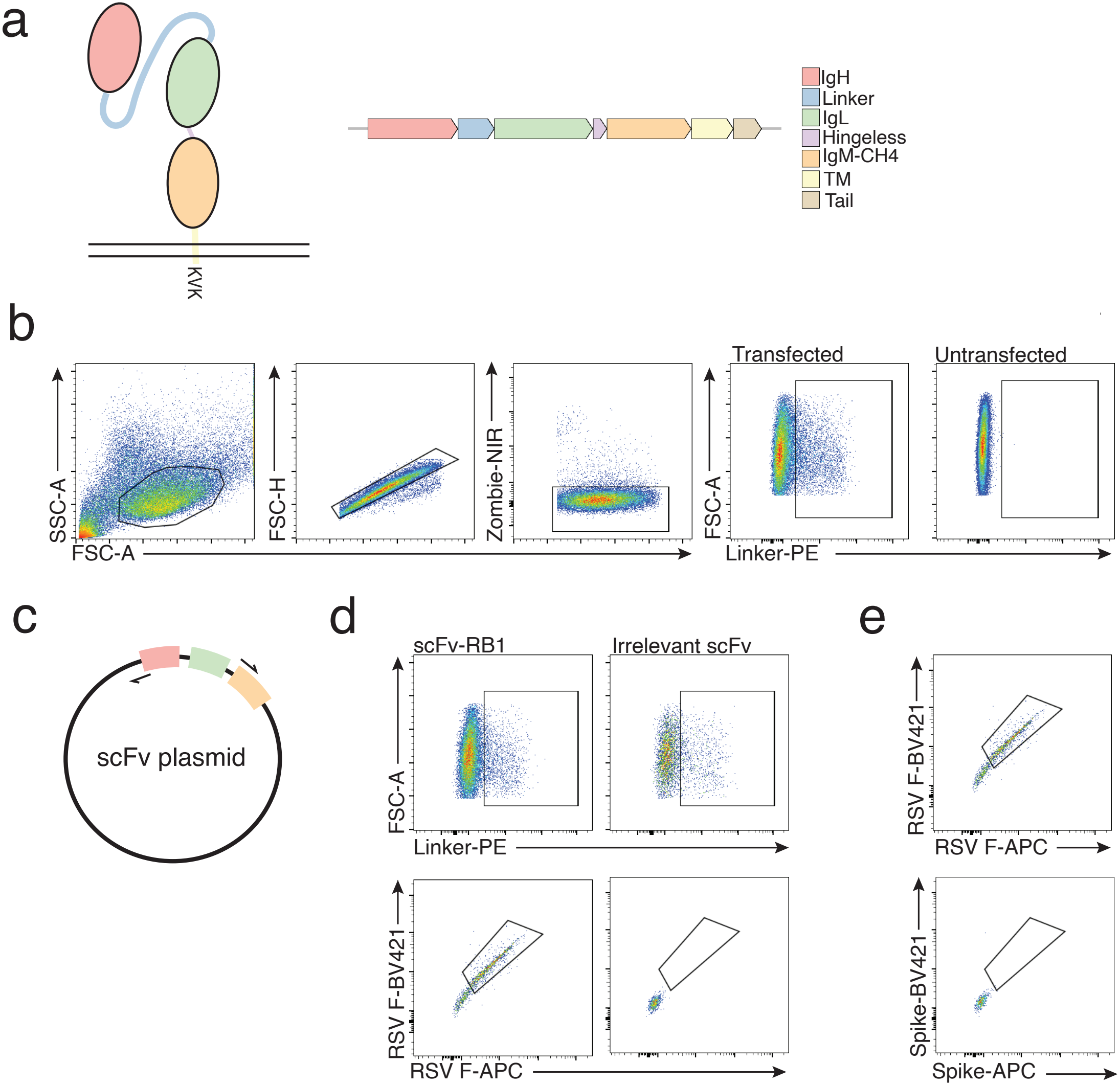
scFv can be displayed on the surface of cells using the IgM CH4 domain and is antigen specific. (a) scFv-CH4 structure and design. (b) HEK293T cells transiently transfected with plasmid containing scFv-CH4 were stained with an anti-Whitlow linker antibody. (c) Schematic of scFv exchange primers that can be used to change the antigen specificity of the scFv-CH4 construct. The leader sequence of IgH is not replaced. (d) scFv-RB1 and an irrelevant scFv were stained with anti-Whitlow linker and RSV F protein baits. (e) scFv-RB1 specificity was confirmed by staining RB1-transfected HEK293T cells with either RSV F protein or SARS-CoV-2 spike antigen. In (e), the plots shown are pre-gated on Whitlow linker positive cells.

### Antigen specificity of scFv-C_H_4

To confirm our scFv system retained antigen binding characteristics, we used fluorescently tagged RSV pre-fusion glycoprotein (pre-F) in flow cytometry. We found HEK293T transfected with C_H_4-scFv-RB1 bound RSV pre-F, whereas an irrelevant C_H_4-scFv – derived from S309, a SARS-CoV-2 binding monoclonal (14), did not (Figure 1d). C_H_4-scFv-RB1 did not bind SARS-CoV-2 Spike baits (Figure 1e).

### scFv-C_H_4 as a display platform

We then wanted to confirm that alterations to the antigen binding site would impact antigen recognition. Informed by the crystal structure of RB1 complexed with pre-F (15), we selected seven heavy chain CDR residues that form the antigen interface and performed alanine substitutions (S28A, D30A, N107A, G105A, S108A, Y56A and Y110A; Figure 2a), using PCR primers that allowed the introduction of a new gene block spanning this portion of the heavy chain (Table 2). We anticipated these changes would ablate antigen binding. Indeed, we found that whilst surface expression was maintained, pre-F binding was entirely lost when all contact points were mutated (Figure 2b). To estimate the sensitivity of the system to find rare cells expressing a relevant scFv (simulating affinity maturation), we mixed cells transfected with either wildtype or mutant RB1 scFv to titrate down the wildtype binding cells to 50, 10, 1 and 0.1% of the input cells (Figure 2c). The system was able to retrieve single rare, antigen-specific cells amongst 999 irrelevant input cells.

**Figure 2.**
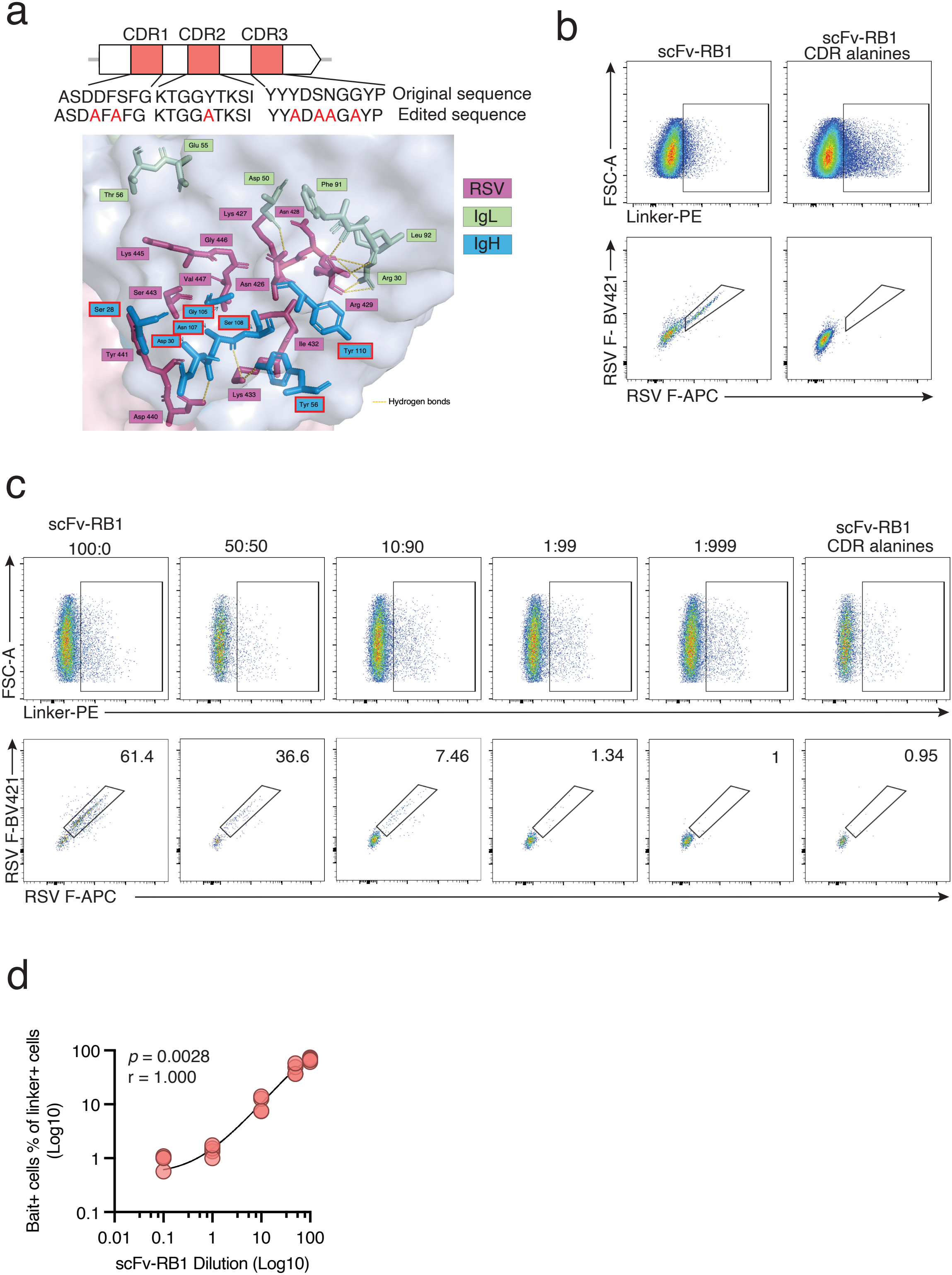
Mutations introduced into the heavy chain paratope disrupts antigen binding detected with flow cytometry. (a) Schematic outlining alanine mutations in the CDRs of scFv-RB1 heavy chain. In the PyMOL image, the residues that were changed are highlighted in red. (b) Flow cytometry of HEK293T cells transfected with either scFv-RB1 and scFv-RB1-alanines were stained for the Whitlow linker and RSV F bait binding. (c) HEK293T cells transfected with scFv-RB1 were diluted with HEK293T cells transfected with scFv-RB1-alanines to final percentages of 50, 10, 1 and 0.1% of the scFv-RB1 cells. Rare bait positive cells remained identifiable by flow cytometry down to 1:999 dilutions. (d) Results of n = 3 experiments of (c) and analysed using a Spearman correlation.

### Surface detection of scFv-C_H_4

Having established surface detection with an anti-linker antibody, we sought a detection reagent that bound the surface anchoring C_H_4. Using an anti-IgM hybridoma, IF11, previously shown to be specific for C_H_4 (25,26), we compared surface detection of RB1-scFv-C_H_4 by either an anti-linker monoclonal or the hybridoma supernatant with a secondary. We found IF11 offered equivalent surface detection, as the commercial anti-Whitlow linker antibody (Figure 3a, b & c). The hybridoma allows the C_H_4 anchored display system to be used to screen V_H_ and V_L_ mutations without the possibility that the linker antibody might block the antigen-scFv interaction through steric hinderance and additionally allows screening of alternate linkers (both their sequence and length), with relevance not just for antibody discovery and refinement but also for chimeric antigen receptor evaluation.

**Figure 3.**
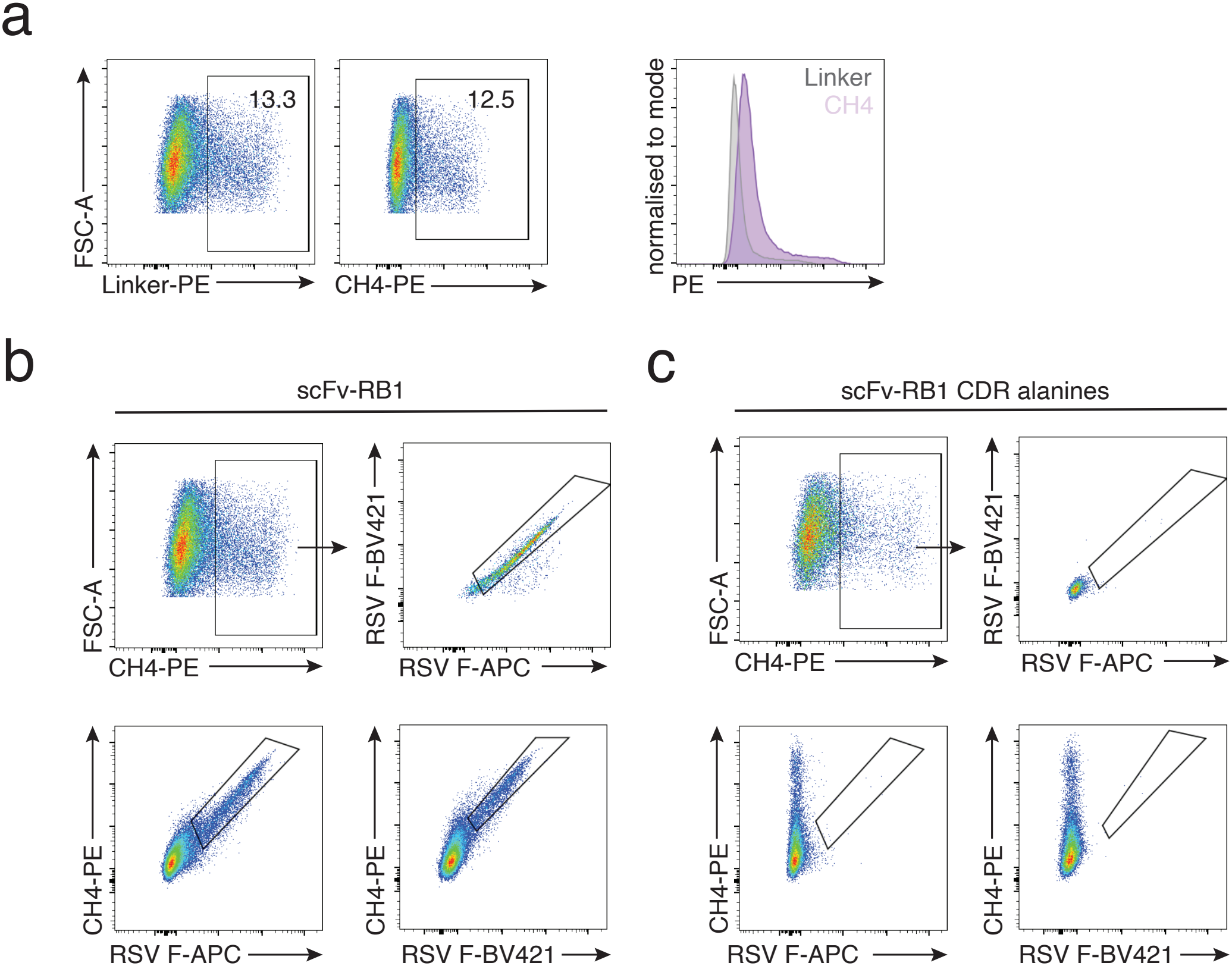
Anti-IgM C_H_4 antibody can be used for the detection of surface scFv-CH4. (a) HEK293T cells were transfected with scFv-RB1 and stained with supernatant from IF11 hybridoma cells, which binds the C_**H**_4 domain of IgM plus a secondary anti-mouse IgG or with an anti-Whitlow linker antibody. (b & c) HEK293T cells transfected with either scFv-RB1 (b) or scFv-RB1 alanines (c) were analysed for the ability to bind the RSV-F protein bait via flow cytometry. The upper panel demonstrated C_**H**_4 positive cells from total live cells, which are then gated to bait positive cells. The lower panel shows live cells, comparing C_**H**_4 staining to each bait stain.

## Discussion

Here we describe a streamlined system for the mammalian expression of an scFv by presenting it on IgM’s terminal C_H_4. An scFv linked to an immunoglobulin superfamily domain (IgSF) is a context reminiscent of *in vivo* applications of scFv: engineered antibodies and CAR-T cell therapies. The C_H_4 domain of our scFv will undergo central tolerance, similar to IgG-C_H_3 based minibodies currently in trials (22). The primary sequences of IgG C_H_3 and IgM C_H_4 show homology (60% similarity between Uniprot annotated domains, using BLOSUM62). As a proof-of-principle, we show that full-length antibody can be reformatted to scFv-C_H_4 and evaluated using flow cytometry. With commercial gene synthesis, it takes approximately 5-7 days to screen individual scFv. In our hands, the availability and validation of fluorescently tagged (or taggable) antigen was the time-limiting step, as with other FACS-based display technologies.

There are advantages over full-length IgM-based display. Firstly, our scFv-C_H_4 system is a single plasmid system, irrespective of kappa or lambda light chain usage. Secondly, the heavy chain VDJ and light chain VJ regions are only separated by 18 x 3 bp, so single inserts can be used to introduce variations in both chains. Surface detection is not dependent on anti-linker reagents and so linker length and sequence can also be screened. scFv-C_H_4 are agnostic to how V_H_, V_L_ or linker variation is achieved – error-prone PCR, overlap PCR, degenerate bases, and synthesised oligonucleotide libraries could all be used to generate compatible inserts.

Our approach does have limitations. Firstly, the system permits transfection of multiple scFv-C_H_4 constructs per cell. Consequently, in library-based screens it might be necessary to sort and sequence a reference population, such as linker-expressing cells that have modest bait binding. Comparing scFv sequences from the modest binders with highest binders will show fold-enrichment for candidate scFv sequences. Lead scFv should be confirmed in individual transfections. Secondly, as with all scFv methods, antigen binding might not fully mirror performance as full-length antibodies, risking both false positive and false negative binders. Finally, as a transient expression system, larger libraries might not be faithfully re-generated for each experimental run.

In summary, we have presented an scFv-C_H_4 format that is a convenient method of mammalian cell display. Using C_H_4 to detect surface expression, allows free adjustment to the V_H_, V_L_ and linker sequences. This approach is relevant for antibody discovery, for antibody affinity maturation and, for tuning chimeric antigen receptors for example to adjust off-rate without the complication of cell activation (7,8). Further this minimalist approach without intricate design or laboratory steps, lends itself to future automation and lab-in-the-loop strategies.

## CRediT authorship contribution statement

**Charlotte Chaloner:** Conceptualization, Formal analysis, Investigation, Methodology, Writing – original draft, Writing – review and editing; **Erin R. Spearing:** Formal analysis, Visualization; **John S. Tregoning:** Supervision; **Edward J. Carr:** Conceptualization, Funding acquisition, Methodology, Supervision, Writing – original draft, Writing – review and editing.

## Acknowledgements

We thank Greg Findlay for helpful discussions and Patricia Mongini, Pavel Tolar and Peter Rosenthal for kindly sharing reagents. We gratefully acknowledge the Cell Science, and Flow Cytometry STPs at the Francis Crick Institute for technical support and assistance in this work.

## Data availability

Data will be made available upon request.

