## Supplementary methods for "Single-chain variable fragment anchoring with C_H_4 IgM for mammalian display"

**Supplementary materials and methods**

Table 1 Sequences of gene blocks used in experiments

| **Gene block name** | **Sequence** |
| --- | --- |
| TCN032_scFv_hingeless_whitlow | ATAGGGAGACCCAAGCTGGCTAGCGCCACCATGGACTGGACCTGGAGGATCCTCTTCTTGGTGGCGGCCGCCACAGGCGCGCACTCCCAGGTGCAATTGCAGGAGTCGGGCCCAGGACTGGTGAAGCCTTCGGAGACCCTGTCCCTCACCTGCACTGTCTCTGGTTCGTCCATCAGTAATTACTACTGGAGCTGGATCCGGCAGTCCCCAGGGAAGGGACTGGAGTGGATTGGGTTTATCTATTACGGTGGAAACACCAAGTACAATCCCTCCCTCAAGAGCCGCGTCACCATATCACAAGACACTTCCAAGAGTCAGGTCTCCCTGACGATGAGCTCTGTGACCGCTGCGGAATCGGCCGTCTATTTCTGTGCGAGAGCGTCTTGTAGTGGTGGTTACTGTATCCTTGACTACTGGGGCCAGGGAACCCTGGTCACCGTCTCGAGCGGCAGCACCAGCGGCAGCGGCAAGCCCGGCAGCGGCGAGGGCAGCACCAAGGGCGACATCCAGATGACCCAGTCTCCATCCTCCCTGTCTGCATCTGTAGGAGACAGAGTCACCATCACTTGCCGGGCGAGTCAGAACATTTACAAGTATTTAAATTGGTATCAGCAGAGACCAGGGAAAGCCCCTAAGGGCCTGATCTCTGCTGCATCCGGGTTGCAAAGTGGGGTCCCATCAAGGTTCAGTGGCAGTGGATCTGGGACAGATTTCACTCTCACCATCACCAGTCTGCAACCTGAAGATTTTGCAACTTACTACTGTCAACAGAGTTACAGTCCCCCTCTCACTTTCGGCGGAGGGACCAGGGTGGAGATCAAAGTGGAGCCCGATGTCTACTTGCTGCCACCAGCCCGGGAGCAGCTGAACCTGCGGGAGTCGGCCACCATCACGTGCCTGGTGACGGGCTTCTCTCCCGCGGACGTCTTCGTGCAGTGGATGCAGAGGGGGCAGCCCTTGTCCCCGGAGAAGTATGTGACCAGCGCCCCAATGCCTGAGCCCCAGGCCCCAGGCCGGTACTTCGCCCACAGCATCCTGACCGTGTCCGAAGAGGAATGGAACACGGGGGAGACCTACACCTGCGTGGTGGCCCACGAGGCCCTGCCCAACAGGGTCACCGAGAGGACCGTGGACAAGTCCACCGAGGGGGAGGTGAGCGCCGACGAGGAGGGCTTTGAGAACCTGTGGGCCACCGCCTCCACCTTCATCGTCCTCTTCCTCCTGAGCCTCTTCTACAGTACCACCGTCACCTTGTTCAAGGTGAAATGATGACTCGAGTCTAGAGGGCCCGTTTAAACCCGCTGA |
| S309_scFv_gblock | ATGGACTGGACCTGGAGGATCCTCTTCTTGGTGGCGGCCGCCACAGGCGCGCACTCCCAGGTGCAGCTGGTGCAGAGCGGCGCCGAGGTGAAGAAGCCCGGCGCCAGCGTGAAGGTGAGCTGCAAGGCCAGCGGCTACCCCTTCACCAGCTACGGCATCAGCTGGGTGAGACAGGCCCCCGGCCAGGGCCTGGAGTGGATGGGCTGGATCAGCACCTACCAGGGCAACACCAACTACGCCCAGAAGTTCCAGGGCAGAGTGACCATGACCACCGACACCAGCACCACCACCGGCTACATGGAGCTGAGAAGACTGAGAAGCGACGACACCGCCGTGTACTACTGCGCCAGAGACTACACCAGAGGCGCCTGGTTCGGCGAGAGCCTGATCGGCGGCTTCGACAACTGGGGCCAGGGCACCCTGGTGACCGTGAGCAGCGGCAGCACCTCCGGAAGCGGCAAGCCCGGCTCCGGAGAGGGCTCTACCAAGGGAGAGATCGTGCTGACCCAGTCCCCCGGCACCCTGAGCCTGTCCCCCGGCGAGAGAGCCACCCTGTCTTGCAGAGCCAGCCAGACCGTGAGCTCCACATCTCTGGCCTGGTACCAGCAGAAGCCCGGCCAGGCCCCCAGACTGCTGATCTACGGCGCCAGCAGCAGAGCCACCGGCATCCCCGACAGATTCAGCGGCAGCGGCAGCGGCACCGACTTCACCCTGACCATCAGCAGACTGGAGCCCGAGGACTTCGCCGTGTACTACTGCCAGCAGCACGACACCAGCCTGACCTTCGGCGGCGGCACCAAGGTGGAGATCAAGGTGGAGCCCGATGTCTACTTGCTG |
| RB1_scFv_gblock | AGGATCCTCTTCTTGGTGGCGGCCGCCACAGGCGCGCACTCCGAAGTTCAGCTTGTAGAAAGCGGCGGCGGCCTAGTGAGACCCGGCAGAAGCCTGAGACTTAGCTGCACCGTGAGCGGCTTCAGCTTCGACGACAGCGCCATGAGCTGGGTGAGACAGGCCCCCGGCAAGGGCCTGGAGTGGATCAGCTTTATCAAGAGCAAGACCTACGGTGGAACCAAGGAGTACGCCGCCAGCGTGAAGGGCAGATTCACCATCAGCAGAGACGACAGCAAGAACATCGCCTACCTGCAGATGAACAGCCTGAAGACCGAGGACACCGCCGTGTACTACTGCACCAGAGGCGCCCCCTACGGTGGAAACAGCGACTACTATTACGGCCTGGATGTGTGGGGCCAGGGTACCACAGTGACTGTGAGCAGCGGCAGCACCAGCGGCAGCGGCAAGCCCGGCAGCGGCGAGGGCAGCACCAAGGGCGACATCCAGATGACCCAGAGCCCCAGCAGCCTGAGCGCCTCTGTGGGCGACAGAGTAACCATCACCTGCAGAACCAGCCAGGACGTGAGAGGCGCCCTGGCCTGGTACCAACAGAAGCCCGGCAAGGCCCCCAAGCTGCTGATCTTCGACGCCAGCAGCCTGGAGACCGGCGTGCCCAGCAGATTCAGCGGCAGTGGTAGCGGTACCGTGTTCACCCTGACGATCAGCAGCCTGCAGCCCGAGGACTTCGCCGCCTACTACTGCCAGCAGTTCCTGGACTTCCCCTTCACCTTCGGCCAGGGCACCAGACTGGAGATCAAGGTGGAGCCCGATGTCTACTTGCTG |
| RB1_IgH_alanines | AGCTGCACCGTGAGCGGCTTCGCCTTCGCCGACAGCGCCATGAGCTGGGTGAGACAGGCCCCCGGCAAGGGCCTGGAGTGGATCAGCTTTATCAAGAGCAAGACCGCCGGTGGAACCAAGGAGTACGCCGCCAGCGTGAAGGGCAGATTCACCATCAGCAGAGACGACAGCAAGAACATCGCCTACCTGCAGATGAACAGCCTGAAGACCGAGGACACCGCCGTGTACTACTGCACCAGAGGCGCCCCCTACGCCGGAGCCGCCGACGCCTATTACGGCCTGGATGTGTGGGGC |
